# Automated photographic identification of Eastern box turtles with implications for capture-recapture modeling

**DOI:** 10.64898/2026.12.02.770845

**Authors:** J.A. Royle, Benjamin C. Augustine, Angela K. Fuller

## Abstract

Capture-recapture studies rely on accurate individual identification, which can be substantially enhanced through automated photographic identification methods. In this paper, we apply the Speeded Up Robust Features (SURF) algorithm for key point detection to match photos of Eastern box turtles (*Terrapene carolina*) collected as part of a capture-recapture study. The key findings are: (1) the SURF algorithm achieves a match success rate on-par or superior to existing methods, such as neural networks; (2) the accuracy rate is notably influenced by the number of examples of each individual in the data set, a pattern also reported for other photo-matching algorithms (Matthé et al. 2017) whose implications for capture-recapture modeling have received little attention; and (3) we discuss the challenge of classifying singletons (individuals captured only once), exploring a thresholding approach to balance singleton accuracy with the production of false singletons. Our findings suggest that current machine learning and artificial intelligence methods require additional information to effectively resolve the problem of singleton identification and underscore the potential of the SURF algorithm to enhance capture-recapture modeling.

## INTRODUCTION

Capture-recapture methods are widely used in population ecology and wildlife management to estimate population size and other demographic parameters (Nichols 1992; McCrea and Morgan 2014) to inform evidence-based conservation and management. Accurate individual identification is a prerequisite to constructing encounter histories (a record of when each individual was detected or not detected during surveys), which form the basis for these models. In recent years there has been rapid growth in the use of computer-assisted methods for individual identification. Methods from the fields of machine learning (ML), artificial intelligence (AI) or computer vision (CV) such as neural networks (Pichler and Hartig 2023; Wahltinez and Wahltinez 2024), and keypoint or feature detection algorithms such as the SIFT (Spatially Invariant Feature Transform) algorithm (Lowe 1999) are now routinely used to automatically identify individuals from photographs (Wahltinez and Wahltinez 2024) for many species including felines (Nipko et al. 2020), salamanders (Schulte et al. 2024), fish (Ellis 2018; Pedersen and Mohammed 2021), sharks (Van Tienhoven et al. 2007) and many species of turtles (Crall et al. 2013, Cross et al. 2014, Calmanovici et al. 2018, Markle et al. 2021, Carter et al. 2014, Beugeling and Branzan-Albu 2014). The SIFT algorithm is implemented in the Hotspotter software (Crall et al. 2013; Nipko et al. 2020). Another algorithm from the field of computer vision is SURF (Speeded Up Robust Features; Bay et al. 2006) which has been used less widely for individual identification in ecology. The SURF key point detector is used by the I3S Pattern+ software, which has been applied to amphibians; however, I3S Pattern+ matches images using only the locations of SURF key points and ignores the SURF feature descriptors (Matthé et al. 2017), whereas the approach we use here matches key points on their descriptors. Keypoint or feature detection algorithms seek to identify key points on an image and make the determination of whether or not the images are of the same individual based on the number of key points in common between images.

Convolutional Neural Networks (CNNs) and key point detector algorithms like SURF fundamentally differ in their approach to feature extraction in images. CNNs are statistical learning methods that rely on large datasets to learn the optimal filters and hierarchical representations of image features through a process of supervised learning. This requirement for substantial training data allows CNNs to adapt to various tasks and datasets, achieving high performance in complex image recognition tasks. In contrast, key point detector algorithms like SURF are not based on statistical learning and do not require training data. Instead, SURF uses pre-defined mathematical techniques to identify and describe key points in images, such as Hessian matrix-based interest points, offering a fixed method that can be applied to any image without prior training. This makes SURF and similar algorithms more straightforward to implement with applications to rare species for which large training datasets do not exist, but potentially less adaptable to specific or evolving tasks compared to CNNs.

Typical classification performance metrics such as precision, recall, accuracy, and specificity are commonly used to evaluate machine learning models at the sample level, focusing on quantities like true positives, false positives, true negatives, and false negatives. However, these sample-level statistics do not directly translate to the evaluation metrics crucial for capture-recapture studies, such as missing detections, extra detections, and the production of so-called “ghosts” (false individuals). This misalignment presents a substantial blind spot in the classification literature when applied to capture-recapture contexts. Although precision and recall measure the ability of a classifier to correctly identify matching samples, they fail to adequately address the challenges of constructing accurate encounter histories. In capture-recapture, failure to match a sample to other samples produces “ghosts” – individuals that appear to be unique, and this causes positive bias in population size estimates (Lukacs and Burnham 2005). In addition, despite widespread application of ML/AI methods to photo identification, these methods have not gained much traction in practical applications of capture-recapture. The reason for this is that, despite attainment of high levels of match accuracy, they do not permit the construction of encounter histories without exhaustive manual validation of samples. In particular, they do not provide guidance on the identification of singletons – samples with no matching records. ML algorithms are incapable of identifying samples that do not have a match (i.e., singletons) and committing the error of falsely matching such samples with others in a data set will understate the frequency of singletons and likely also produce bias in capture-recapture estimates. Thus, while conventional metrics used in classification can indicate general performance of algorithms at the sample level, they do not capture the nuanced requirements of capture-recapture studies, necessitating the development and application of more specialized metrics and methodologies to address these unique challenges.

We apply the SURF algorithm to a data set of 553 photographs of Eastern box turtles (*Terrapene carolina*) collected as part of a capture-recapture study between 2019 and 2023. We investigate the classification accuracy of the SURF algorithm and the relationship between classification accuracy and the number of examples of an individual in the training set, demonstrating that accuracy is highly dependent on the number of like-ID samples. Matthé et al. (2017) observed a similar pattern for four photo-matching algorithms applied to amphibian databases; here we quantify the relationship using logistic regression and consider its implications for the use of machine learning output in capture-recapture applications. Finally, we discuss the problem of classifying singletons – that is, samples which do not have a true match. Low match scores might be evidence that a sample is a singleton, but we show, using a match score thresholding approach, that one cannot achieve high accuracy in identifying singletons without increasing the production of false individuals (or “ghosts”, see Lukacs and Burnham 2005; Kodi et al. 2024). We conclude by suggesting that for ML methods to be useful in the context of capture-recapture, it is essential that classification errors be accounted for explicitly in the models that link ML output to encounter histories.

## METHODS

### Key point detection using the SURF algorithm

The SURF algorithm is a widely used computer vision algorithm for photo matching and it has an efficient R implementation in the `image.dlib` package (Wijffels 2022: https://CRAN.R-project.org/package=image.dlib), and thus the application workflow from data archiving to capture-recapture analysis can be performed entirely within an R environment (R Core Team 2022). The SURF algorithm identifies key points on an image, and each key point is characterized by a feature vector of length 64, **f**, which is based on local properties of the key point related to the gradient in x- and y-directions in the vicinity of the key point (Bay et al. 2006). Let *n_i_* be the number of key points found for image *i*. This can vary dramatically from image to image depending on the quality of the image, background, lighting and other considerations, and of course it varies among individuals based on their unique features related to coloration and pattern.

Key point detection using the SURF algorithm requires tuning of two parameters (Oyallon and Rabin 2015). There is a detection threshold *dt* (labeled *d_H_* in Oyallon and Rabin 2015) which isolates local maxima from noise and controls how conservative the algorithm is at finding key points on an image. Low values produce more key points and vice versa. In practice, we will establish a value of *dt* using a training data set, varying the value to optimize algorithm performance (see below). Once key points are identified for each image, key points are matched between images based on the distance between their feature vectors. This is done using a nearest neighbor distance threshold (NN-DT) (Lowe 2004; Bay et al. 2008). Nearest neighbor key points between images can be found using the `get.knnx` function in the R package FNN (Beygelzimer et al. 2024). Because a key point on one image could have many points on another image that are similar distances from it, it is recommended (Bay et al. 2006) that the nearest distance be compared with the 2^nd^ nearest neighbor and the match is deemed important if the ratio of the first to second distances, say *dr*, is less than some threshold value which can be regarded as a tuning parameter of the algorithm. Otherwise, a putative matching pair of points is deemed spurious and discarded. This distance ratio threshold can be modified, so that higher numbers produce more common key points and vice versa. Thus, in practice, one also sets a distance ratio threshold to determine whether key points match, based on the ratio, say *dr* = *d*_1_ / *d*_2_ where *d*_1_ is the distance between the nearest neighbor and *d*_2_ is the distance to the 2^nd^ closest point (Bay et al. 2006). So, for example, we might determine that a focal key point on image A is a match to some putative matching key point on image B having distance between them of *d*_1_ if *d*_1_ / *d*_2_ < 0.6, where *d*_2_ is the distance between the focal point on image A and the next closest point on image B. In practice we establish both *dt* and *dr* based on labeled images (i.e., images of known-ID individuals).

The result of applying the SURF algorithm is depicted in Fig. 1 where the SURF algorithm was applied to two photos of the same individual box turtle but collected on different survey occasions. The key points identified by SURF are shown with solid dots (green on the left, red on the right) and the key points for the left image are connected by white lines to their nearest-neighbor match on the right. We see that key points are often associated with distinctive yellow blobs on the box turtle shell, and the SURF algorithm tends to find the same key points in both images. Inspecting the various key points on both images makes it clear that matching key points is a highly fallible operation. There are some points on the images that are clearly the same points, but they are not matched. In general, identifying nearest-neighbor matches when there are a lot of key points is a challenging task.

**Figure 1.**
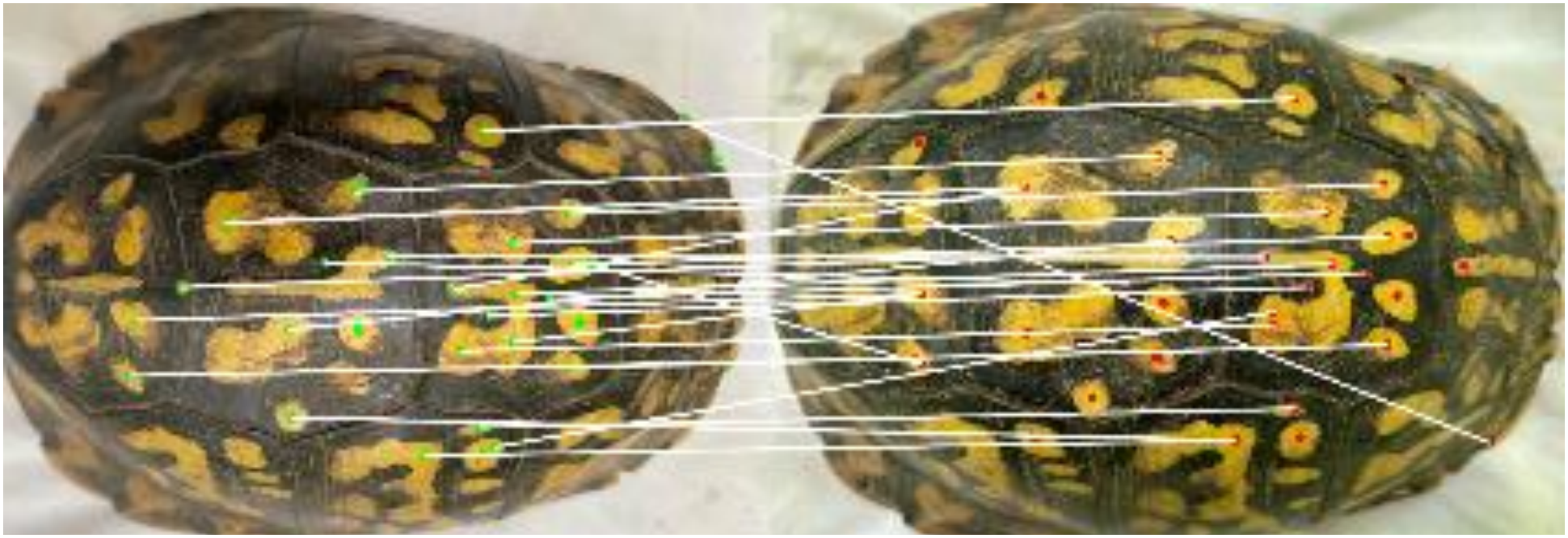
Illustration of the SURF algorithm applied to photos of the same box turtle collected on two different survey occasions (Photos by A. Royle). Key points are identified on each image, and then the nearest-neighbors in feature space are identified using the get.knnx function in the R package FNN (Beygelzimer et al. 2024). They are linked here by white lines. (the code to do this is from the R help file for image_surf).

Once key points are identified on an image, and compared against each of the other images, one must establish a rule for determining whether any two images are the same individual, or not. In principle, the number of common key points between images *i* and *j*, say *n_i_*_, *j*_, could itself serve as evidence for or against concluding that the photos match. However, because images have a variable number of key points, it makes sense to standardize this quantity as follows:

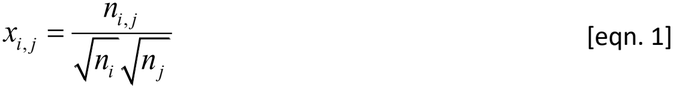

where *n_i_* and *n _j_* are the number of key points found on images *i* and *j*, respectively. Furthermore, transformation of *x_i_*_, *j*_ might be warranted for certain modeling purposes, for example to reduce skew. In our analyses below, we log-transformed *x_i_*_, *j*_ when applying these scores to the task of image comparison.

To evaluate performance of the algorithm, we assume we have a labeled data set (i.e., images of known ID), in which case to assign an “identity” to a given image, say image *i*, we will compute *x_i_*_, *j*_ for all *j* = 1,…, *n* and then associate image *i* to the identity associated with image *j* that has the highest pairwise match score. Thus, we would deem the assignment “correct” if the identity of images *i* and *j* are the same. In the literature it is common to report summaries such as “top 5 accuracy” in which a “correct” assignment is assessed by whether the true identity of image *i* is within the top 5 highest scoring matches. This process of assigning identity can also be used if you have a known-ID data set and are attempting to attribute identity of a number of unknown samples. For example, you might have an on-going capture-recapture data set but then some incidental sightings of individuals reported by community participants or tourists taking photos. In that case, you have a photo not from a labeled data set, and you can compare the SURF score of that photo to all known, labeled, images. You would then validate the top candidates proposed by SURF to ascertain correctness. In this way, application of key point detectors mainly is a device for saving effort in sorting through photos. Finally, the method can be applied in a completely unsupervised manner, in which there are no labeled images. In this case, one simply computes the pairwise SURF scores and visually verifies whether proposed candidates are in fact true matches.

### Patuxent box turtle data

Field surveys for eastern box turtles were conducted between May and November each year from 2019 through 2023 at Patuxent Refuge, Laurel MD, by the first author, and several field technicians and volunteers each year. Surveys were unstructured visual encounter surveys in which observers wandered study areas without navigation but retained their GPS tracks to establish survey effort maps used in capture-recapture analyses. All turtles were uniquely marked using marginal scute notches. A formal capture-recapture analysis of some of the data appears in Royle and Turner (2022). A photograph was taken of each turtle captured, producing a total of 553 photos over the 5 years including 388 photos that have at least 1 like-ID match in the data set, and thus there were 165 singletons (individuals with only a single example in the data set). The number of samples from 2019-2023 were, respectively, 70, 111, 79, 129 and 164.

The original photos were typically cropped close to the shell during post-field processing (Fig. 2). Typically, these photos are taken on a uniform background such as a grocery bag, paper towel, t-shirt, or pillowcase, but about 5% are not consistent with that protocol. In our analyses we standardized all images to a standard size (300 x 400 pixels, 75 dpi) and converted each full color image to grayscale. We apply the SURF algorithm to all 553 photos and we summarize the performance of the algorithm in terms of match accuracy rate. Match accuracy rate is defined as the probability that a photo with at least 1 match in the data set is matched to a like-ID photo (deemed “correct match”), and also the “top 5 accuracy rate” – the probability that a like-ID photo is in the top-5 scoring candidates. Note that matching photos is not symmetric. The top match of photo A might be photo B of the same individual, which is a correct match, but the top match of photo B might be a different individual.

**Figure 2.**
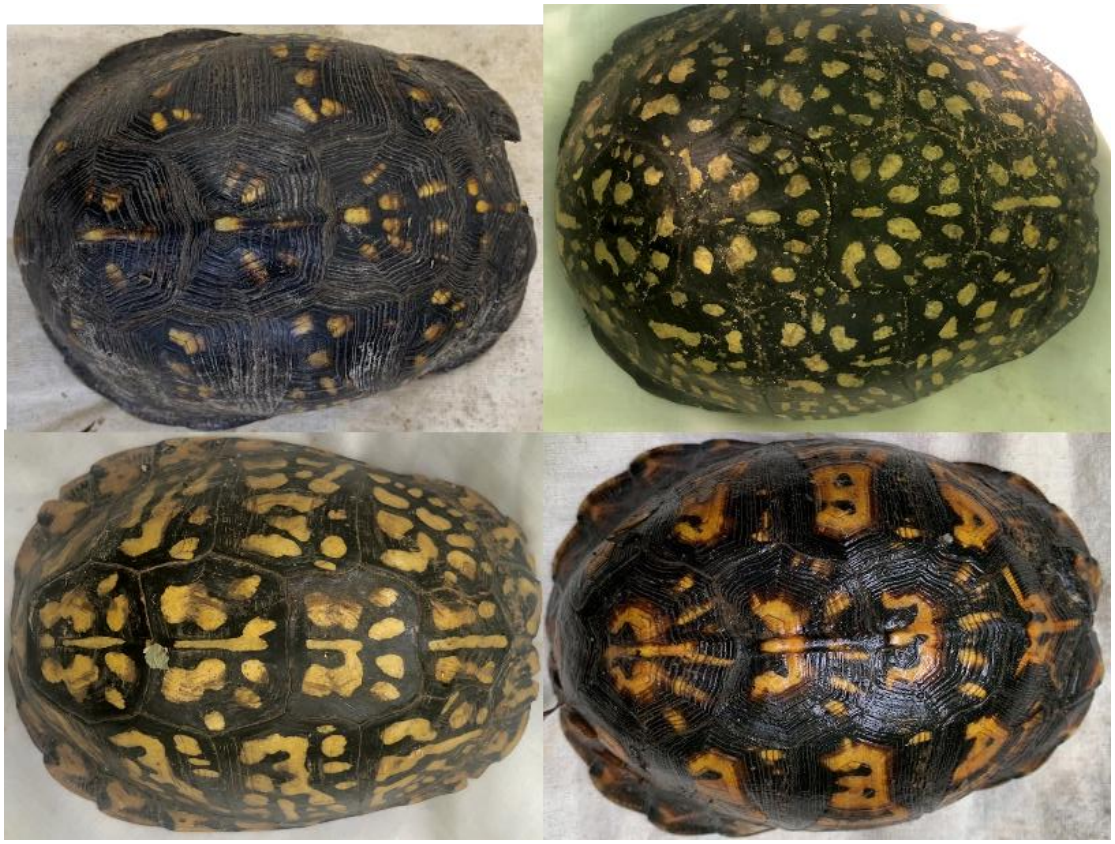
Sample of four raw images from the Patuxent box turtle study as they are archived post-field work. All photos by A. Royle.

We note that the number of examples of each individual in the sample is highly variable, ranging from only 1 for 165 individuals (those individuals captured only 1 time), up to 17 for a single individual. It stands to reason that the accuracy of the classification should depend on how many examples there are of each individual, because individuals with more examples have more opportunities to get correctly matched. We evaluate the accuracy of the algorithm as a function of the number of examples of each individual using logistic regression implemented in the R function glm with response variable *y_i_* = 1 if image *i* was correctly matched to another photo of the same individual identity and covariate *x_i_* = the number of photos of the individual corresponding to sample *i*. This analysis was only performed on images for individuals that were captured 2 or more times, because otherwise no correct match is possible.

Finally, we use the match scores between all samples to assess whether low match scores might be useful to identify singletons. In particular, if we propose a threshold match score such that if all sample matches fall below that threshold, then we might feel confident that such a sample is a true singleton. Using labeled data, we define a lower threshold below which samples are consistent with samples that have no match in the data set, and an upper threshold above which samples are consistent with those that *do* match other samples in the data set. Samples between the lower and upper threshold are deemed ambiguous and are subject to being discarded or further validation or analysis. The box turtle data that support our analyses are available in Royle (2024).

## RESULTS

Classification results for a range of values of the distance ratio tuning parameter are summarized here for the SURF detection threshold *dt* = 30, as there was no improvement in modifying *dt* to 20 or 40. The number of correct matches (defined as the match with the top SURF score), overall the top-1 and top-5 match accuracy, and frequency of non-matches are shown in Table 1. We also show the frequency that a correct ID sample is in the “top 5” of the SURF scores. The match score distributions (log-transformed) for all pairwise true matches and true non-matches are shown in Figure 3. The distributions show some differentiation between matches and non-matches, albeit with substantial overlap.

**Table 1.** Results for the detection threshold of 30. Columns are ‘dr’, the distance ratio threshold used to identify significant key points, the frequency of errors, the frequency in which the top SURF score was the correct ID, the rate of correct matches, and the frequency of top-5 matches.

| dr | top1 |  |  | top5 |  |
|  | errors | matches | rate | matches | rate |
|---|---|---|---|---|---|
| 0.45 | 77 | 311 | 0.8015 | 322 | 0.8299 |
| 0.50 | 63 | 325 | 0.8376 | 344 | 0.8866 |
| 0.55 | 47 | 341 | 0.8789 | 355 | 0.9150 |
| 0.60 | 40 | 348 | 0.8969 | 365 | 0.9407 |
| 0.65 | 34 | 354 | 0.9124 | 369 | 0.9510 |
| 0.70 | 33 | 355 | 0.9149 | 372 | 0.9588 |
| **0.75** | **28** | **360** | **0.9278** | **373** | **0.9613** |
| 0.80 | 32 | 356 | 0.9175 | 373 | 0.9613 |

**Figure 3.**
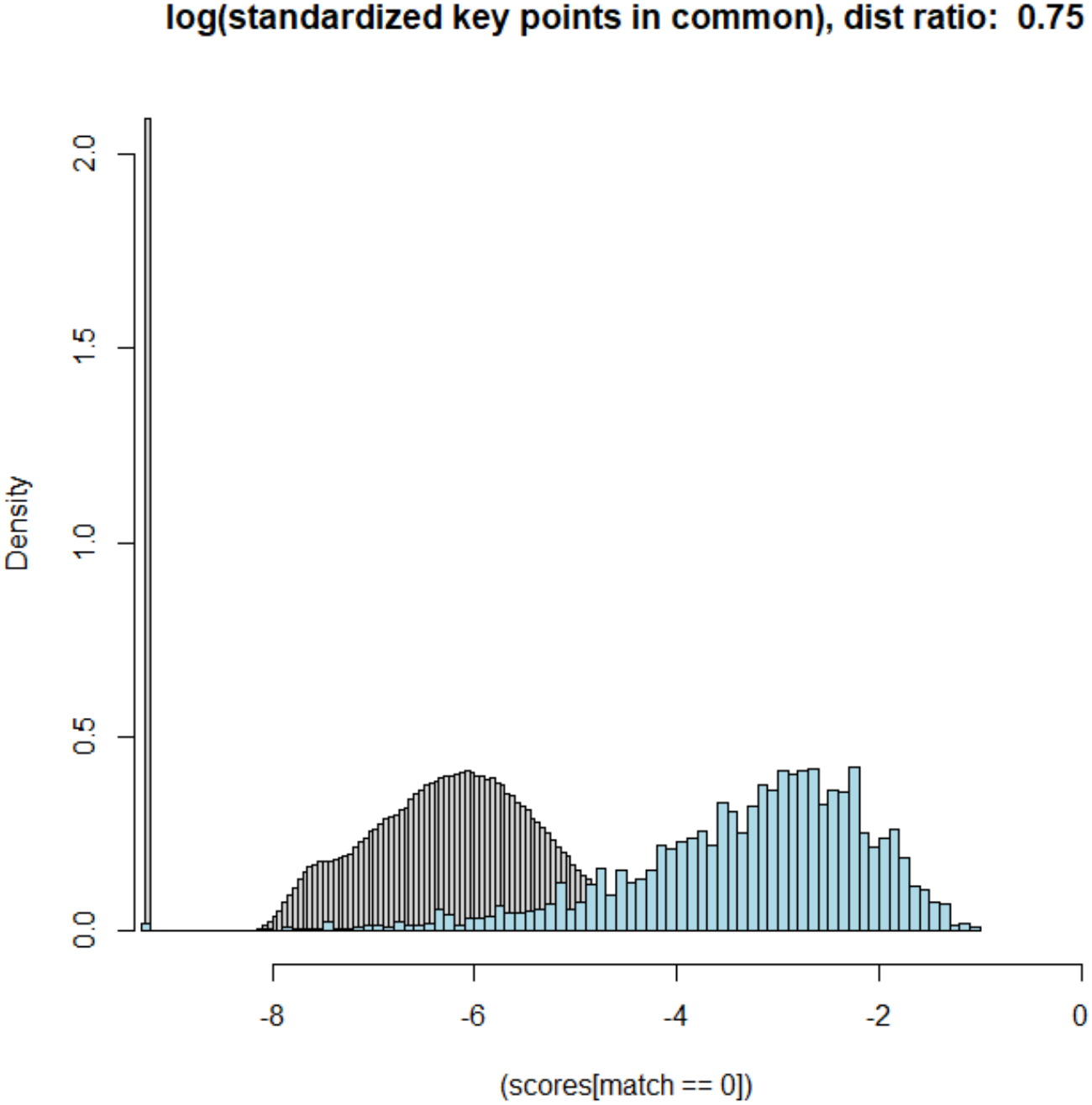
Distributions of the log(match score + .001) (see Eqn. 1) for true matches (blue) and true non-matches (gray). Large density bar on the left represents pairwise matches with 0 key points in common. A small positive number was added before log transformation to accommodate pairwise samples with 0 key points in common.

### Does match success probability depend on sample size?

The frequency of photos of each individual ranged from 2 (45 individuals) up to 17 (1 individual), summarized as follow:

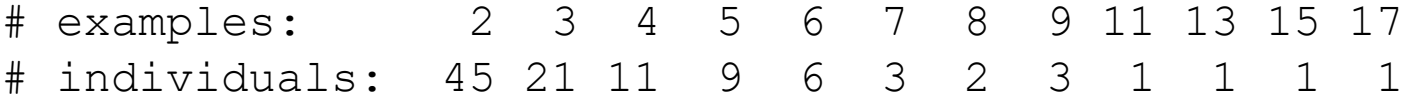

The logistic regression parameter estimates and SE for the covariate effect are summarized in Table 2. For the best-tuned key point detector in which *dt* = 0.75, the model produced an estimated effect for the covariate *x_i_* of 0.482 (SE = 0.138, p-value = 0.00047). The effect is smaller, but more significant, when the key point detector is poorly tuned, and becomes less significant as the algorithm tuning improves, because the number of errors decreases. However, the effect of the number of examples per individual is always significant.

**Table 2.** Effect of the number of examples on an individual in the training set on match accuracy, while varying the distance ratio threshold *dr*. Int. is the intercept of the logistic regression model, beta1 is the coefficient on the number of like-ID samples.

| dr | Int. | beta1 | SE(beta1) |
|---|---|---|---|
| 0.45 | -0.076 | 0.317 | 0.064 |
| 0.50 | -0.171 | 0.418 | 0.084 |
| 0.55 | 0.397 | 0.362 | 0.088 |
| 0.60 | -0.076 | 0.569 | 0.129 |
| 0.65 | 0.129 | 0.566 | 0.140 |
| 0.70 | 0.224 | 0.546 | 0.138 |
| 0.75 | 0.612 | 0.482 | 0.138 |
| 0.80 | 0.583 | 0.443 | 0.122 |

### What about singletons?

If we assign a given sample to the match based on the maximum pairwise score, there will *always* be a top score (albeit with low match scores in some instances) and so any true singletons in the data set will always be assigned, incorrectly, to another sample. That is, all true singletons in a data set will always produce an error in the construction of encounter histories, if images are blindly assigned based on top pairwise match. To address the problem of singleton identification, we need to think of the photographic identification problem as a dual-classification problem: not just as a problem of matching like-ID photos but also as a problem in identifying examples that do not have matches.

To help make decisions about singletons, we evaluate the possibility of thresholding the pairwise score distribution, in which we set a threshold value of the pairwise score such that values below that threshold indicate that samples do not match. If that threshold condition is not achieved *for all pairwise comparisons* then we might assume the sample is a singleton. Figure 3 shows the pairwise score distributions produced for samples with true matches (blue) and without true matches (gray). These are the score distributions that correspond to *dt* = 0.75, the distance threshold that produced the most accurate in-sample validation rate. Given these distributions obtained from applying the algorithm to labeled images, we can study the properties of the SURF classifier with respect to the detection of singletons and the control of false singletons by defining lower threshold *t_l_* such that samples in which all scores are below *t_l_* we deem to be true singletons. We vary *t_l_* to study the accuracy in classifying singletons and the error rate in producing false singletons. The result is shown in Figure 4, where we see the singleton accuracy rate (black) -- the probability of correctly classifying a sample as a singleton – increases to 1 as we increase the score threshold. However, the red circles in Figure 4 show that the number of false singletons produced is also increasing with this threshold. The false singleton rate is expressed as a percentage of the classified singletons. It is very high for low values of the threshold because some photos produce uniformly low pair-wise match scores because they are of lower quality. This demonstrates that thresholding by itself is not a viable solution for trying to identify singletons because setting thresholds to minimize the creation of false singletons produces low accuracy at identifying true singletons.

**Figure 4.**
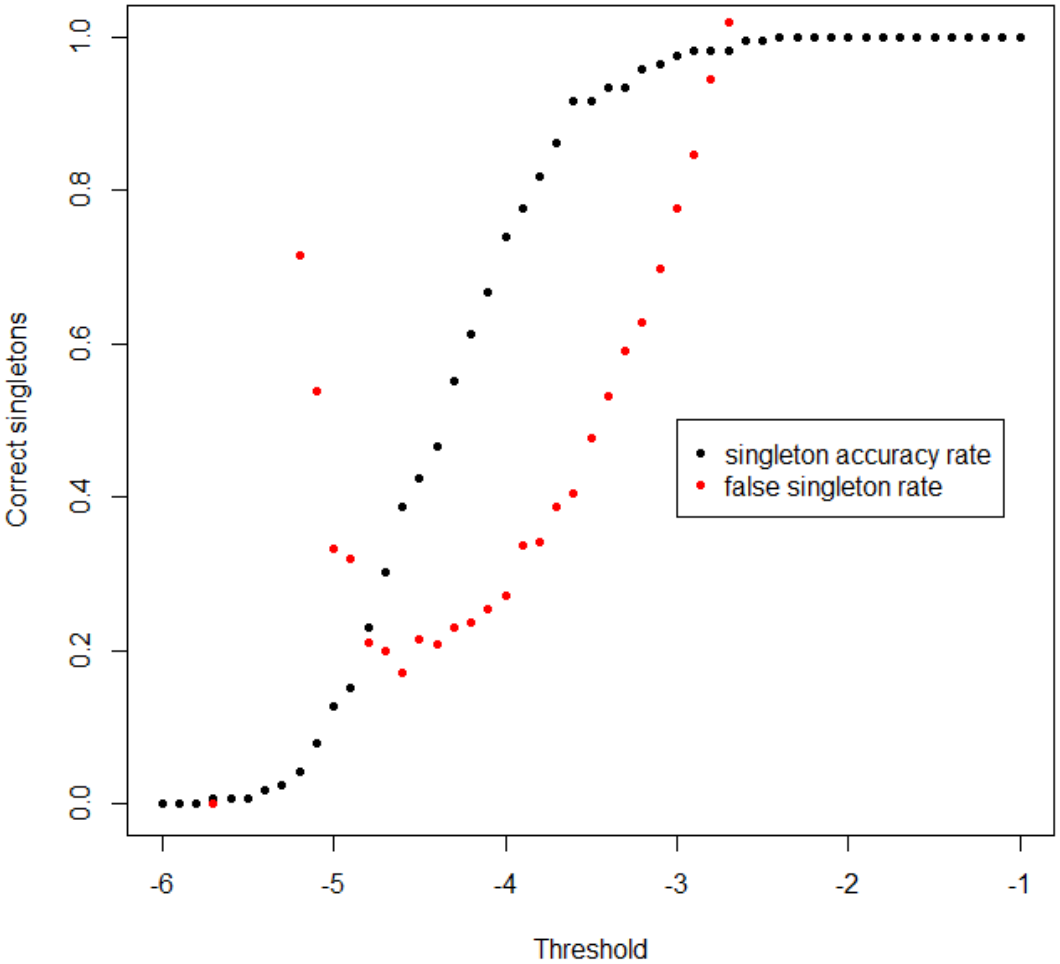
Singleton accuracy rate (black) for the box turtle data – This is the probability of correctly classifying a sample as a singleton as a function of the threshold. The red circles are the false singleton rate, expressed as a percentage of the classified singletons. There is no upper limit on the value of the false singleton rate.

## DISCUSSION

The SURF algorithm offers several advantages over the SIFT algorithm, including more efficient computation and greater stability of key points (Oyallon and Rabin 2015). SURF has seen less use than SIFT in ecological photographic identification. Its key point detector is used in the I3S Pattern+ software, but I3S Pattern+ ignores the SURF feature descriptors and matches images on key point locations alone, and Matthé et al. (2017) attributed the weaker performance of I3S Pattern+ relative to the SIFT-based Wild-ID in most of their amphibian databases to this shortcoming. Our implementation instead matches key points on their SURF descriptors using a nearest-neighbor distance ratio test (Lowe 2004; Bay et al. 2006). The SURF algorithm was adopted for the box turtle classification problem because it has a convenient R implementation in the image.dlib package, and it is advantageous from a practical standpoint to have the project workflow entirely contained within R. Moreover, having the ability to tune the algorithm and inspect the raw output (key point matches between images) allows for the tuning of the “match threshold”, and thus enabling some degree of control over photo matching accuracy. Finally, having the ability to access the raw output from the algorithm is essential for application of capture-recapture models that accommodate classification errors (e.g., Augustine et al. 2020), which is a promising direction of future research.

In terms of match accuracy, the SURF algorithm performs well in matching photos with other photos of the same individual. We achieved an accuracy of about 93% in correctly matching samples to others of the same individual, with a top-5 accuracy of about 96%. This suggests the algorithm is effective for proposing candidates for manual validation in creation of encounter histories. Our results are similar to or better than most other applications of key point finding algorithms to turtle identification. Calmanovici et al. (2018), using I3S Pattern with above-water photos of captured green and hawksbill sea turtles, reported that the correct match was ranked first for 92% of photos (291 of 318) and within the top 20 for 97% (307 of 318). Markle et al. (2021), using the I3S software, reported (best case, not default settings) 87.5% top 1, 93.0% top 2, and 94.5% top 3 accuracy using plastron photos of Blanding’s turtles. Matthé et al. (2017), applying the SURF-based I3S Pattern+ to four amphibian databases, reported top-1 recognition rates of 12.6% to 80.4% for the full databases. Dunbar et al. (2021) reported accuracy from their application of the SIFT algorithm in Hotspotter to sea turtles of 81.5% (top match), increasing to 96.3% by the sixth choice for photos of the face (out of water). But the algorithm was not as accurate for less-favorable circumstances, as they noted “*Overall, when we considered the cumulative match percentages across all images (face views, head views, and in- and out-of-water), HS [Hotspotter] was able to correctly match test photos 79.8% of times in the first choice and up to 91.1% of times within the first 6 choices presented to the user*.” Finally, Cross et al. (2014), applying the SIFT-based Wild-ID software to eastern box turtles, reported that the top-ranked image was never a different individual when the photo was a recapture, although their sample was limited. In general, key point finding algorithms such as SIFT and SURF are well-suited when curated or standardized photos can be obtained, such as for our box turtle study in which most photos were taken on a uniform background. This probably reduces the frequency of spurious key point detections and improves the match success rate of the algorithm, although we have not evaluated this on photos with less standardization.

Consistent with Matthé et al. (2017), who found that recognition rates of several photo-matching algorithms improved considerably as the number of matching images in the database increased, we found that classification accuracy increases with the number of examples of an individual in the training data. As Matthé et al. (2017) noted, this occurs in part because an image with several like-ID matches has more chances for one of them to receive a high score. Our contribution is to quantify this relationship and to highlight its consequences for capture-recapture. When applied in practice, i.e., to a ‘new’ data set, the sample size of images for each individual is a stochastic outcome and will generally vary widely among individuals. Moreover, this effect induces heterogeneous encounter probabilities which then must be modeled at some expense in terms of statistical efficiency or, if not modeled, will produce bias in estimation of density or population size (Dorazio and Royle 2003; Augustine et al. 2020). The implications of this could be broadly relevant to any ML/AI/CV method including statistical learning methods such as convolutional neural networks but, its consequences for capture-recapture estimation have received little attention.

### Identification of singletons

Almost all applications of key point finding algorithms do not discuss the problem of singleton determination, and few consider the creation of encounter histories (but see Matthé et al. 2017, who discuss bias in capture-recapture estimates caused by false rejection errors). This is ironic because, ostensibly, the primary motivation for the use of ML/AI/CV methods to determine individual identity of a sample is to create encounter histories for fitting capture-recapture models. For extremely large data sets, these methods could potentially streamline the workflow to construct encounter histories. However, for this to be effective, there must be a reliable method for identifying photos that do not match any other photo. i.e., the determination of singletons. Singleton encounter histories are crucial in the fitting of capture-recapture models and neglecting this aspect of creating encounter histories will bias parameters of capture-recapture models although this problem has received little attention in the literature (Ashe and Hammond 2022). Classification methods are not well-suited to this problem because it is difficult to learn the characteristics of classes represented by a single specimen and thus modern statistical learning methods are of limited use. Model-based solutions to dealing with singletons have been proposed (Augustine et al. 2020) which can make use of imperfect classification output to avoid having to “make a call” about which class each sample belongs to. Thus, one way forward in making use of machine learning methods in capture-recapture is to adopt latent identity models (Augustine et al. 2020). Given the increasing relevance and importance of computer-based methods for automated interpretation and classification of digital images, we believe that more development of these latent identity methods is needed.

## ACKNOWLEDGEMENTS

This work was initiated with funding from the USGS Powell Center to support the Working Group on Coupled Classification. We are especially grateful to Jan Wijffels (BNOSAC, Belgium) who wrote the R implementation of the SURF algorithm in the R package image.dlib. Any use of trade, firm, or product names is for descriptive purposes only and does not imply endorsement by the U.S. Government. All animal procedures were reviewed and approved by the U.S. Geological Survey’s Eastern Ecological Science Center Institutional Animal Care and Use Committee (ACUC #2019-02P).

## Notes

### Competing Interest Statement

The authors have declared no competing interest.

